# Clonal evolution at single-cell resolution uncovers adaptive responses and off-target treatment resistance in ALK-positive lung cancer

**DOI:** 10.64898/2026.12.18.774787

**Authors:** Anne Petzold, Mohammad Darbalaei, Alicia I. Tüns, Fang Zhao, Sabrina Kwapik, Lara H. Sichward, Julia Kugler, Philip Dujardin, Anna K. Baginska, Marcel Wiesweg, Balazs Hegedüs, Martin Schuler, Nils von Neuhoff, Annette Paschen, Barbara M. Grüner, Alexander Schramm

## Abstract

Although lung cancer remains the leading causes of cancer-related mortality overall, subgroups have been identified that show long-term benefit from molecularly targeted therapy. Particularly, recent studies in patients with lung cancer driven by EML4-ALK fusion oncogenes showcase this precision oncology paradigm with more than 50% of patients without progression at 7 years. Nevertheless, emerging on-target and off-target resistance mechanisms ultimately limit treatment efficacy. Here, we used patient-derived EML4-ALK positive lung cancer models *in vitro* and *in vivo* and high-complexity single-cell barcoding to recapitulate clonal evolution and selection processes under ALK inhibitor brigatinib treatment. Drug-tolerant persisters and drug-tolerant expanding persisters *in vitro* exhibited genomic heterogeneity and clonal selection. By contrast, tumor-initiating capacity rather than drug-induced selection drove the clonal composition of transplanted tumor cells *in vivo* in immunocompromised mice. Importantly, we identified treatment-enriched clones characterized by copy-number variations that included gains the *CEACAM6* locus concomitant with enhanced CEACAM6 expression. CEACAM6-high clones displayed increased resistance to ALK inhibition. Additionally, CEACAM6 levels associated with resistance of ALK-positive lung cancer cells to T cell-mediated killing *in vitro*. These findings suggest a novel role of CEACAM6 in resistance beyond cell-intrinsic mechanisms. In conclusion, ALK inhibitor therapy selects clonal evolution of resistance with CEACAM6 being a novel mediator of off-target resistance in ALK-positive lung cancer.

**Significance:** Off-target resistance is an unresolved issue in EML4-ALK rearranged lung cancer treated with ALK kinase inhibitors. Here, we used single-cell barcoding to decode and overcome resistance in patient-derived EML4-ALK model systems.

## Introduction

Anaplastic lymphoma kinase (ALK) rearrangements define a distinct molecular subtype of non–small cell lung cancer (NSCLC), occurring in approximately 3-7 % of all NSCLC cases (1,2). The treatment of EML4-ALK NSCLC represents one of the most transformative success stories in modern oncology. The development and clinical integration of small molecule ALK inhibitors, including crizotinib, ceritinib, alectinib, brigatinib, lorlatinib, and, most recently, nelakaldib have revolutionized the management of this molecularly defined subset of lung cancer. Targeted therapies are now established in first-line treatment regimens due to their ability to induce deep and durable responses, significantly prolonging progression-free and overall survival (3–8). As a result, patients who once faced a dismal prognosis now experience extended periods of disease control, with some achieving long-term remission. This shift underscores the power of precision medicine in oncology and serves as a benchmark for future targeted therapies.

Despite these remarkable advances, the emergence of resistance remains a major clinical hurdle that limits the potential for cure. While approximately half of all patients develop resistance through on-target mechanisms, such as secondary mutations within the ALK kinase domain (e.g., L1196M, G1269A, C1156Y, or the gatekeeper mutation L1198F), an equally significant proportion exhibit ALK-independent resistance. These off-target resistance pathways are diverse and complex, involving bypass signaling through alternative receptor tyrosine kinases (RTKs), activation of downstream survival pathways (e.g., MAPK, PI3K/AKT), epithelial-to-mesenchymal transition (EMT), histological transformation (e.g., to small cell lung cancer), or microenvironment-mediated escape mechanisms (reviewed in (9)). The coexistence of both on-target and off-target resistance pathways highlights the adaptive plasticity of cancer cells under sustained therapeutic pressure.

Crucially, the precise mechanisms by which selective pressure from ALK inhibitors shapes tumor evolution—particularly at the single-cell level—have remained poorly understood. Bulk sequencing approaches, while valuable, often obscure the clonal architecture and dynamic interplay between subpopulations within heterogeneous tumors. To address this gap, we here employed high-complexity single-cell barcoding in patient-derived EML4-ALK positive NSCLC models. The tumor cells were derived from two independent EML4-ALK-positive patients with advanced disease, with malignant cells isolated from pleural effusions, thus capturing a clinically relevant setting of advanced-stage disease. By labeling individual cells with unique molecular barcodes prior to treatment, we were able to track clonal dynamics over time and identify subpopulations expanding or being suppressed in response to therapy, enabling the lineage tracing of individual tumor cells both *in vitro* and *in vivo*. This approach allowed reconstructing the evolutionary trajectories of tumor clones following selection pressure induced by ALK-targeting therapy.

## Materials and Methods

### Patients and diagnostics

The primary patient material was collected from patients treated at University Medicine Essen - Ruhrlandklinik or the Department of Medical Oncology at University Hospital Essen. Patients provided informed consent for the use of their tumor-derived specimens in accordance with institutional guidelines established by the West German Biobank. Patients PF521 and AP59 were diagnosed with an EML4-ALK fusion positive NSCLC, and the fusion was verified using the Archer FusionPlex panel by the Department of Pathology at the University Hospital Essen. PF521 patient-derived were established from a treatment-naïve male patient (10). AP59 was established from the pleural effusion a pretreated female patient.

### Cloning of the Single Cell Clone Tracer (CORE) library

Firstly, a PCR fragment coding for GFP followed by a random 9-nucleotide barcode sequence was amplified and GFP-9N amplicons were ligated into a linearized MSCV; PGK-Puro backbone plasmid. The resulting retroviral MSCV-GFP-9N BC; PGK-Puro vector (hereafter referred to as CORE plasmid) thus contained up to 4^9^ (= 262.144) unique barcode sequences.

### Transformation of chemically competent *E. coli*

Chemically competent *E. coli* One ShotTM Stbl3^TM^ were transformed by adding 0.2-1 μg of plasmid DNA at 42 °C for 45 seconds. Transformed bacteria were incubated on ice, subsequently resuspended in 100 μl of S.O.C. medium (Super Optimal Broth with Catabolite repression) and incubated for 1 h at 37 °C. To ensure barcode library complexity, several transformation reactions with 0.2-1 µg of introduced DNA each were pooled and incubated as liquid cultures with 100 µg/mL ampicillin overnight at 37°C and 180 rpm. Plasmid isolation was performed using the QIAGEN Plasmid Maxi Kit (Qiagen, Hilden, DE, Cat. No. 12162) following the manufacturer’s instructions.

### Cell culture

PF521, AP59 and HEK293FT cells were cultivated in RPMI 1640 (RPMI supplemented with 10% FBS and antibiotics). Cells were passaged once they reached 70-90% confluency. Cell numbers were determined by Trypan Blue (Invitrogen, Waltham, MA, USA) and quantification viable cells was achieved using a Countess 3 Automated Cell Counter (Invitrogen, Waltham, MA, USA). All cells were maintained in a humidified incubator at 37 °C with 5 % CO2. To minimize contamination, all procedures were performed under a laminar flow hood. The absence of mycoplasma contamination was routinely verified by polymerase chain reaction (PCR).

### Viral transfection of human cells

All viral work was performed under biosafety level 2 conditions. For the production of retroviral particles, cells were transfected with 3 μg of the packaging plasmid and 1.5 μg of the envelope plasmids (gag/pol retro and VSV-G retro), together with 3 μg of the CORE barcoding plasmid, using the TransIT®-LT1 (Mirus Bio LLC, Cat No. 6600) transfection reagent. For the production of lentiviral particles, cells were transfected with 3 μg of each lentiviral packaging plasmid (pSPAX and pMD2.VSV-G) together with the plasmid of interest (pFCIV-CEACAM6), using FuGene (Promega Corporation, Madison, WI, USA) according to the manufacturer’s instructions. PF521 and AP59 primary lung cancer cells were transduced by replacing the standard growth medium with viral supernatants supplemented with hexadimethrine bromide (Polybrene, Sigma-Aldrich (Merck), Darmstadt, Germany). The cells were transduced using a multiplicity of infection (MOI) <20% to minimize the probability of multiple barcode integrations per cell. After transduction, cells were sorted based on GFP expression, respectively using an S3TM Cell Sorter (Bio-Rad Laboratories).

In both cases, cells were gently washed with DPBS after 24 hours, and the medium was replaced with supplemented RPMI. Viral supernatants were collected 48 and 72 hours post-transfection. To remove residual packaging cells, the supernatants were centrifuged at 1300 rpm for 5 minutes, filtered through 0.45 am filters, and stored at −80 °C until further use.

### Modulation of CEACAM6 expression

Lentiviral pLKO.1 small hairpin RNA (shRNA) plasmids targeting CEACAM6 were obtained as bacterial stocks from Horizon Discovery (shRNA clone ID: V3SVHS09-7649284), as well as the corresponding scrambled control plasmid (VSC11399). The pFCIV-CEACAM6 overexpression plasmid (Add gene plasmid #1493003) was a gift from James Fleckenstein. Lentiviral particles were produced as described before (11). PF521 primary lung cancer cells were transduced by replacing the standard growth medium with viral supernatants supplemented with hexadimethrine bromide (Polybrene, Sigma-Aldrich (Merck), Darmstadt, Germany). Following transduction, cells were sorted based on Venus or RFP expression using an S3 Cell Sorter (Bio-Rad Laboratories, Hercules, CA, USA). The non-transduced (fluorescence-negative) fraction was collected and used as the corresponding control population for the CEACAM6 overexpression (OE) cell line in PF521.

### Drug supply and preparation

For all experiments, alectinib, brigatinib, ceritinib, ensartinib, lorlatinib, and dasatinib were purchased from commercial supplier (MedChemExpress, Monmouth Junction, NJ, USA). Stock solutions were prepared in dimethyl sulfoxide (DMSO; Sigma-Aldrich, St. Louis, MO, USA), aliquoted, and stored at −20°C according to the manufacturer’s recommendations. Working concentrations were freshly prepared immediately before use by diluting the stock solutions in the appropriate medium. The final DMSO concentration was maintained constant across all treatment conditions and did not exceed 0.1% (v/v).

### Cell proliferation assay

Cell proliferation and viability were assessed using the 3-(4,5-dimethylthiazol-2-yl)-2,5-diphenyl-2H-tetrazolium bromide (MTT) assay. Cells (600 to 5,000 cells per well, depending on the time point and cell line) were seeded into 96-well plates in 50 µL of culture medium. After overnight incubation, adherent cells were treated with 50 µL of the respective drug concentrations. At the specified time points, 10 µL of MTT solution (5 mg/mL) was added to each well, followed by incubation for 4 hours at 37 °C in a humidified atmosphere. Subsequently, 100 µL of MTT solubilization solution was added per well, and plates were either stored at −20 °C until use or directly processed by incubating them overnight at 37 °C in a humidified atmosphere. Absorbance was measured at 595 nm, with 655 nm as the reference wavelength, using the iMark Microplate Reader (Bio-Rad Laboratories, Hercules, CA, USA). For combination treatment using brigatinib and dasatinib combination treatment, Bliss values were calculated using an online tool (scikeep.com). Bliss values>10 indicate synergy, values between 10 and 20 represent moderate synergy, and values >20 denote strong drug synergy.

### Longitudinal monitoring of cell confluence

To monitor cell confluence over time during drug treatment, cells were seeded in 6-well plates, and confluence was assessed optically at defined time points. PF521 cells were imaged using the NYONE automated cell imager using the corresponding NYONEReader cell recognition software (SYNENTEC GmbH, Elmshorn, Germany) to calculate confluency, whereas AP59 cells were analyzed using the Cytation Imaging System and its corresponding Gen5 cell recognition software (BioTek Instruments, Winooski, VT, USA). Before each measurement, cultures were washed once with DPBS, the medium was replaced to remove dead cells, and cells were subsequently re-treated with the appropriate compound. Between measurements, plates were maintained in a humidified incubator at 37 °C with 5 % CO2.

For experiments designed to track DTP (drug-tolerant persister) cells and the subsequent clonal expansion of DTEP (drug-tolerant expanding persister) cells, drug treatment was initiated once cultures reached >50 % of their confluent capacity and continued until confluence declined to below 10 %. After this reduction, cells were further cultured with or without treatment, as indicated, and confluence was monitored periodically until clonal outgrowth of DTEPs became evident.

### Anoikis survival assay

To assess anoikis survival, cells were plated onto poly-HEMA-coated (poly-2-hydroxyethyl methacrylate) or uncoated 6-well plates for 24 hours at 37 °C and 5 % CO2 in a humidified incubator. Cells were stained using a 1:25 dilution of the appropriate Annexin V antibody (BioLegend, Cat. No. 640936; BD Horizon, Cat. No. 563972) in 1× binding buffer and a 1:1,000 dilution of Hoechst 33258. Acquisition was performed on a BD FACSCelesta Analyzer. Further downstream analyzes were performed using FlowJo Software v10.

### Flow cytometry

To detect CEACAM6 protein expression cells were harvested and resuspended in FACS buffer containing CEACAM6 antibody (BD Biosciences, Cat. No. 746047; 1:100). Cells were stained for 30 minutes at room temperature in the dark. A counterstain was then performed using FACS buffer containing Hoechst 33258 pentahydrate (bis-benzimidazole) (Thermo Fisher Scientific, Waltham, MA, USA) at a 1:1000 dilution to assess the fraction of dead cells. Data analysis was performed using a FACSCelesta flow cytometer (BD Biosciences, San Jose, CA, USA) and FlowJo software, v10 (FlowJo LLC, Ashland, Oregon).

### T cell killing assay

Tumor cells were seeded in 96-well plates at a density of 5,000 cells per well and allowed to adhere overnight. The following day, cells were either loaded with HLA-A2-restricted Melan-A peptide (ELAGIGILTV, 1 μg/mL; synthesized at the Division of Peptide Synthesis, German Cancer Research Center, Heidelberg, Germany) for 1 hour at 37°C or left untreated. After antigen loading, cells were washed twice with DPBS. Melan-A/HLA-A2-specific CD8^+^ T cells were then added at an effector-to-target ratio of 1:1 or left untreated. Cell confluency was longitudinally imaged using the Incucyte® SX5 Live-Cell Analysis System and analyzed with the corresponding software Incucyte 2025C (Sartorius AG, Göttingen, Germany).

### Barcode amplification and DNA preparation

For barcoded cells or tumor samples, gDNA was isolated by ethanol precipitation using the Puregene Tissue Kit (QIAGEN GmbH, Hilden, Germany) as recommended by the supplier. In all cases, DNA was resuspended in nuclease-free water. DNA concentration and purity were quantified using a Qubit 4 Fluorometer (Thermo Fisher Scientific, Waltham, MA, USA) with the Qubit dsDNA 1x HS Assay Kit (Invitrogen, Waltham, MA, USA). For NGS barcode library pooling, DNA concentration was normalized to ≥1,500 ng per sample.

Barcode Amplification Barcode regions were amplified by PCR using KAPA HiFi HotStart ReadyMix (KAPA Biosystems, Wilmington, MA, USA) in a S1000 thermal cycler (Bio-Rad Laboratories, Hercules, CA, USA). To minimize PCR bias, each sample was amplified in at least three independent reactions, each containing equal amounts of DNA input. Multiplex primers were used to incorporate Illumina sequencing adapters, primer binding sites, and unique dual-index barcodes in a single reaction. For preparative gel extraction, bands of the expected size were excised from agarose gels using a scalpel under UV transillumination. Next, DNA was purified using the Zymoclean Gel Extraction Kit (Zymo Research Corp., Irvine, CA, USA) and eluted in nuclease-free water.

### Next-generation sequencing

For barcode library preparation, samples were pooled equimolarly to a final concentration of 10 nM. Sequencing was performed using the NextSeq 2000 (Illumina, San Diego, CA, USA) with P2 chemistry (400M reads) at the Genomics Core Facility of the European Molecular Biology Laboratory (Heidelberg, Germany). A single-end 100 bp read was performed, and 30 % PhiX spike-in control was included to ensure sequencing accuracy. Reads per barcode per sample were extracted from FASTQ files.

### Optical Genome Mapping

The Saphyr System (Bionano Genomics, San Diego, CA, USA) was used in combination with its corresponding software, Bionano Access (Bionano Genomics, San Diego, CA, USA) and Bionano Solve (Bionano Genomics, San Diego, CA, USA). Isolation of genomic DNA from PF521 and AP59 cells as well the subsequent workflow was performed as previously described (12).

### RNA sequencing and data analysis

Total RNA from PF521 and AP59 cells and clones derived thereof was prepared using QIAGEN RNeasy mini kits (QIAGEN, Hilden, Germany). RNA Libraries were prepared and sequenced by Singleron Biotech (Cologne, Germany). Briefly, RNA quantity and integrity were confirmed using QubitTM RNA High Sensitivity Assay Kits (cat#Q10211, InvitrogenTM) and High Sensitivity RNA ScreenTape (cat#5067-5579, Agilent) prior to sample processing according to the instructions of the AccuraCode® RNA-Seq kit V2 (cat# 10710174, Singleron Biotechnologies GmbH). Upon reverse transcription, cDNA was labeled with sample-specific barcodes and unique molecular identifiers, then pooled and amplified. A total of 50 ng of cDNA was used to construct sequencing libraries, which were sequenced on an Illumina NovaSeq X platform using a paired-end 150 bp sequencing strategy. Raw reads were processed to gene expression matrices using CeleSCOPE v2.7.4 (multi_bulk_rna workflow; www.github.com/singleron-RD/CeleScope); Singleron Biotechnologies GmbH). R2 FASTQ files containing transcript sequences were demultiplexed using well-specific barcodes extracted from the corresponding R1 FASTQ files. Raw FASTQ files were processed using Singleron’s standard pipeline and analyzed in R using DESeq2 (13). Network and GSEA analyzes was performed using standard workflows implemented in R Studio (R 4.5.2; cran.rstudio.com). Sequencing data are available from SRA.

### Cell line transplantation and *in vivo* drug sensitivity testing

All animal experiments were conducted in accordance with the ethical guidelines and approved protocols issued by the Landesamt für Verbraucherschutz und Ernährung Nordrhein-Westfalen. Female and male NOD scid gamma (NSG) mice were used in equal proportions to account for potential sex-dependent differences in tumor development and treatment response. Animals were housed in individually ventilated cages under specific pathogen-free conditions with controlled temperature and humidity and a 12-hour light/dark cycle, and food and water were provided ad libitum.

Tumor cells were injected subcutaneously into both flanks of recipient mice to assess tumor formation, growth, and therapeutic response. Cell suspensions were adjusted to a concentration of 5×10^5^ cells per tumor and mixed 1:1 with a carrier matrix, either Cultrex Basement Membrane Extract, Type 3 (R&D Systems, Minneapolis, MN, USA) or Matrigel (Corning, Corning, NY, USA). A final volume of 100 μL per site was injected subcutaneously using a 27-gauge needle attached to a sterile syringe. Tumor-bearing mice were randomized into treatment groups once tumors had reached a volume of > 100 mm³ on both flanks or > 150 mm³ on a single flank. Animals received oral gavage of vehicle control (5% DMSO in 5% glucose), brigatinib (20 mg/kg), or ceritinib (25 mg/kg) twice weekly. Dosing schedules were adapted to the growth kinetics of each model. For PF521 BC, animals received three doses of vehicle control or ceritinib once tumors reached the predefined treatment volume, whereas the brigatinib regimen consisted of two initial doses followed by a treatment pause and re-initiation with two additional doses. For AP59 BC, animals received six doses of vehicle control, ceritinib, or brigatinib. Brigatinib treatment was paused for four weeks after the initial six doses and subsequently re-initiated with six additional doses.

### Mathematical modelling of clonal abundance dynamics

To analyze clonal abundances across samples, ranked-abundance distributions (RAD) were generated by sorting all barcode counts in decreasing order. To enable direct comparison between samples with different total barcode numbers, each RAD was normalized to a fixed maximum rank R. This produced normalized RADs, represented as a probability distribution, where *a_r_* denotes the relative abundance of the barcode at rank *r*.

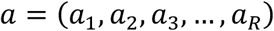

Clonal diversity was quantified using Shannon entropy *H_R_* at the chosen maximum rank *R*, calculated with the RADanalysis package in R (14):

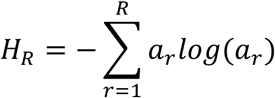

To compare differences in barcode composition between samples, the Kullback-Leibler divergence was computed pairwise. For two samples *P* and *Q*, with *P_i_* and *Q_i_* denoting the relative abundance of barcode *i*, the divergence is calculated using:

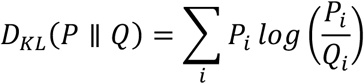

For the direct comparison of two conditions (A and B), the relative abundances (*p*) were plotted by calculating the mean abundance µ(*p*) across *n* replicates:

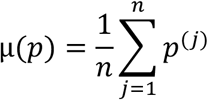

The variability across replicates was quantified as:

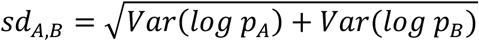

To obtain absolute barcode abundances 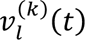, the relative abundance 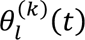 of barcode *l* was scaled by the total population size under condition (*k*), the total population size, represented by tumor volume or confluence *V*^(*k*)^(*t*):

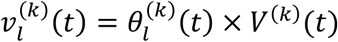

To quantify how each clone grows under treatment condition (*k*) compared to another treatment condition or control (*m*), the treatment-resistance measure 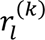 is used (15). Here, points on the diagonal indicate identical clonal abundance under both conditions, whereas points above or below the diagonal reflect enrichment under treatment (*k*) or treatment (*m*), respectively.

The resistance measure is defined as:

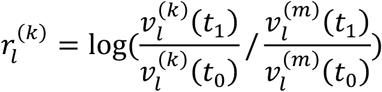

### Statistics

Mean ± standard error of the mean (SEM) are shown. Statistical significance was assessed using experiments with at least three independent biological replicates, the applied statistical tests are indicated in each figure legend, analyzed using GraphPad Prism 10.6.1 (GraphPad Software, San Diego, CA, USA). In all graphs, p-values are reported as follows: p ≤ 0.05 (*), p ≤ 0.01 (**), p ≤ 0.001 (***).

## Results

### Generation and validation of a novel DNA barcoding platform

To assess the cellular response to targeted therapies in patient-derived ALK-positive NSCLC models, we utilized PF521 (16) and the newly generated AP59 cell line, both derived from patients with EML4-ALK rearranged lung cancers. For this purpose, a novel nine nucleotide (9N) single-cell DNA barcoding platform termed CORE **(Figure 1)** was generated to enable longitudinal tracking of clonal dynamics under ALK-targeted therapeutic pressure. This barcode library contains a plasmid pool encoding up to 4^9^ (= 262,144) unique barcode sequences **(Figure 1A)**. Deep sequencing confirmed that the plasmid pool of the newly designed CORE library propagated in *E. coli* contains at least 177,512 unique barcodes that were evenly distributed with more than 95% of unique barcodes being represented by up to 100 reads per barcode, indicating broad and largely uniform barcode representation **(Figure 1B)**. Moreover, uniform composition of the four bases at each position of the barcode sequence **(Figure 1C)** was confirmed using kpLogo (17). The barcode library was then transduced into PF521 and AP59 cells (1 x 10^6^ each), which were subsequently sorted for GFP expression. In PF521 and AP59 cells, 10.4 % and 4.5% of cells were found GFP-positive, corresponding to an estimated 104,000 and 45,000 barcodes, respectively **(Figure S1A, B)**. Importantly, barcoding did not alter sensitivity to ALK TKI treatment and retroviral transduction in turn did not affect barcode representation in PF521 cells **(Figure 1D, Figure S2)**. The high-complexity single-cell barcode CORE library thus enables the tracing of individual cells within complex, polyclonal cancer-cell populations.

**Figure 1.**
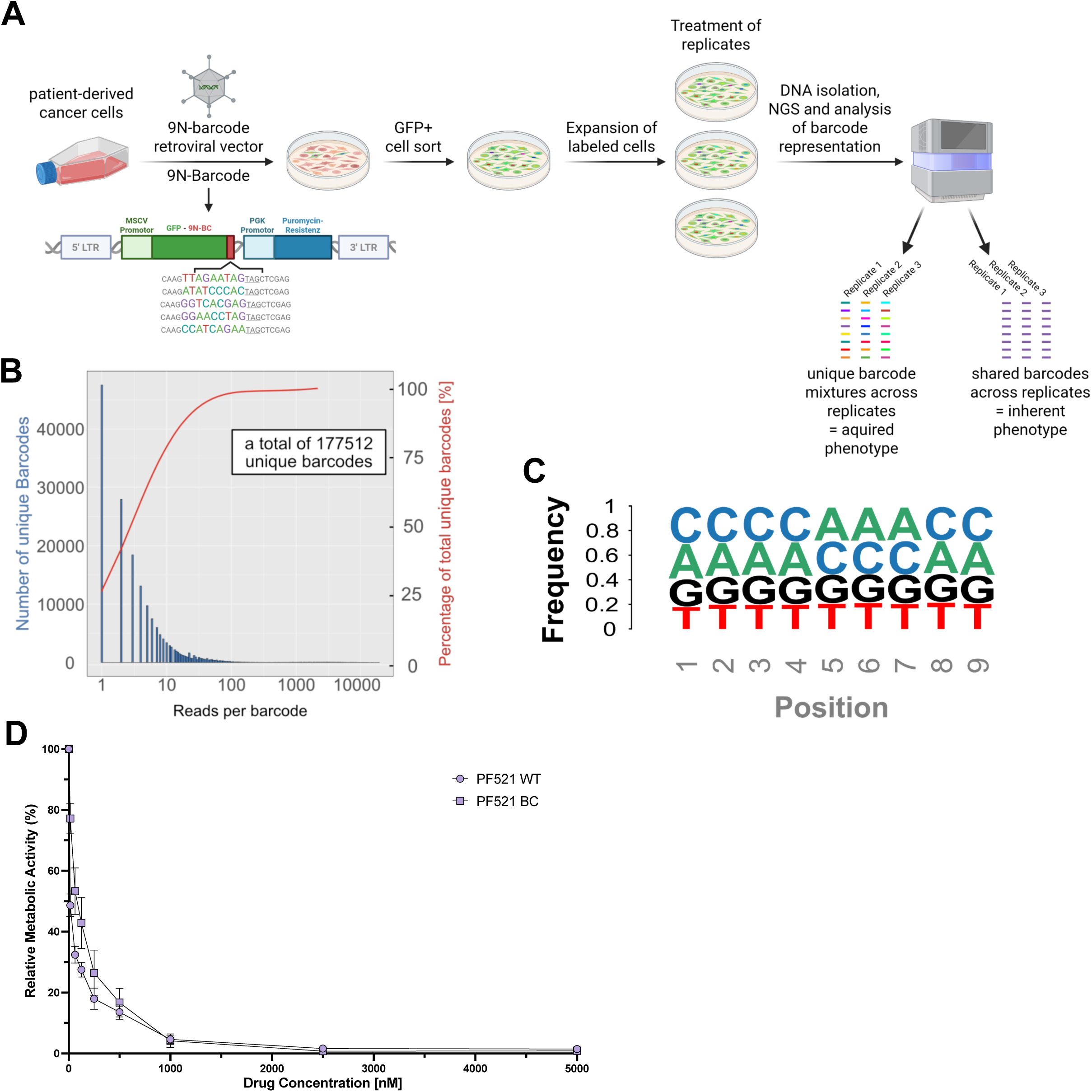
Workflow and characterization of the CORE barcode library. **A,** The CORE workflow. Cell lines of interest were transduced with the CORE library at a low (< 20%) multiplicity of infection (MOI). The barcode vector contains a 9-nucleotide barcode (BC) combined with a fluorescent GFP reporter controlled by MCSV promoter. Following selection, cells were expanded into replicates. At the endpoint of the experiment, cells were harvested, genomic DNA was isolated, and barcode sequences were PCR amplified and subjected to sequencing (NGS) to assess the number of unique barcodes and their relative abundance. **B,** Complexity of the CORE barcode library. The library complexity was estimated by NGS of the library plasmid pool at a depth of ≈ 5.3 x 106 reads. At least 177,512 unique barcodes are present in the pool. Distribution of read number of unique barcodes depicted in blue. The cumulative barcode distribution in the library is plotted in red. **C,** CORE library sequence diversity. Nucleotide composition at each position indicates a balanced sequence arrangement. Graph generated using kpLogo (Wu & Bartel, 2017). **D,** Normalized metabolic activity of PF521 cells following 72 hours of continuous treatment with Brigatinib (MTT assay, n = 3).

### Clonal trajectories of barcoded ALK positive cells *in vitro*

First, we used the CORE system to assess clonal evolution *in vitro* using barcoded PF521 and AP59 cells exposed to the second-generation ALK inhibitor, brigatinib. In order to track selection processes, cells were either continuously or discontinuously treated and monitored over time. Cells that survived short-term treatment were termed drug-tolerant persisters (DTP) and were collected when the absolute cell number reached a minimum **(Figure 2A, B)**. In parallel experiments, brigatinib was removed at the time of minimal cell confluence to generate a drug-tolerant expanding persister (DTEP) population **(Figure 2A, B)**. Interestingly, when cells were cultivated beyond day 4 in the presence of brigatinib, fast-dividing PF521 cells did not regrow (data not shown), while slow-cycling AP59 cells reached a minimum cell number at day 10 (DTPd10) and then recovered to give rise to a resistant population (RP, **Figure 2B**). To analyze treatment intensity related effects on clonal composition, PF521 cells were also treated with the IC50 concentration of brigatinib (termed Brigatinib-low, **Figure 2A**). Barcode sequences from Brigatinib-low (PF521 only), DTP, DTEP and RP (AP59 only) populations were obtained by quantitative sequencing and compared to vehicle control treated cells to reveal the clonal composition at each time point and condition. Kullback–Leibler divergence analysis revealed evidence for clonal selection specifically following high-dose brigatinib treatment in PF521 cells, while Brigatinib-low treatment resulted in virtually identical clonal spectra when compared to controls **(Figure 2C)**. By contrast, treatment for five or ten days with high-dose brigatinib did not induce immediate clonal selection in slow-cycling AP59 cells **(Figure 2D)**. Instead, AP59 cells that recovered after continuous treatment (RP) displayed a significant reduction in clonal diversity, while DTEPs showed reduced number of barcodes, albeit to a lesser extent. As an orthogonal mathematical approach, the Shannon index was calculated as a surrogate for barcode diversity. Here, a drop in the Shannon index indicating clonal selection was only observed in PF521 cells treated with high-dose brigatinib **(Figure 2 E)**. In AP59 cells, reduced entropy indicating a narrowed clonal spectrum was most prominent in RP cells **(Figure 2F)**. Both, Kullback-Leibler divergence and the Shannon index thus support the notion that clonal selection is effective in ALK-positive cells exposed to high-dose Brigatinib *in vitro* in both, fast-cycling PF521 and slow-cycling AP59 cells.

**Figure 2.**
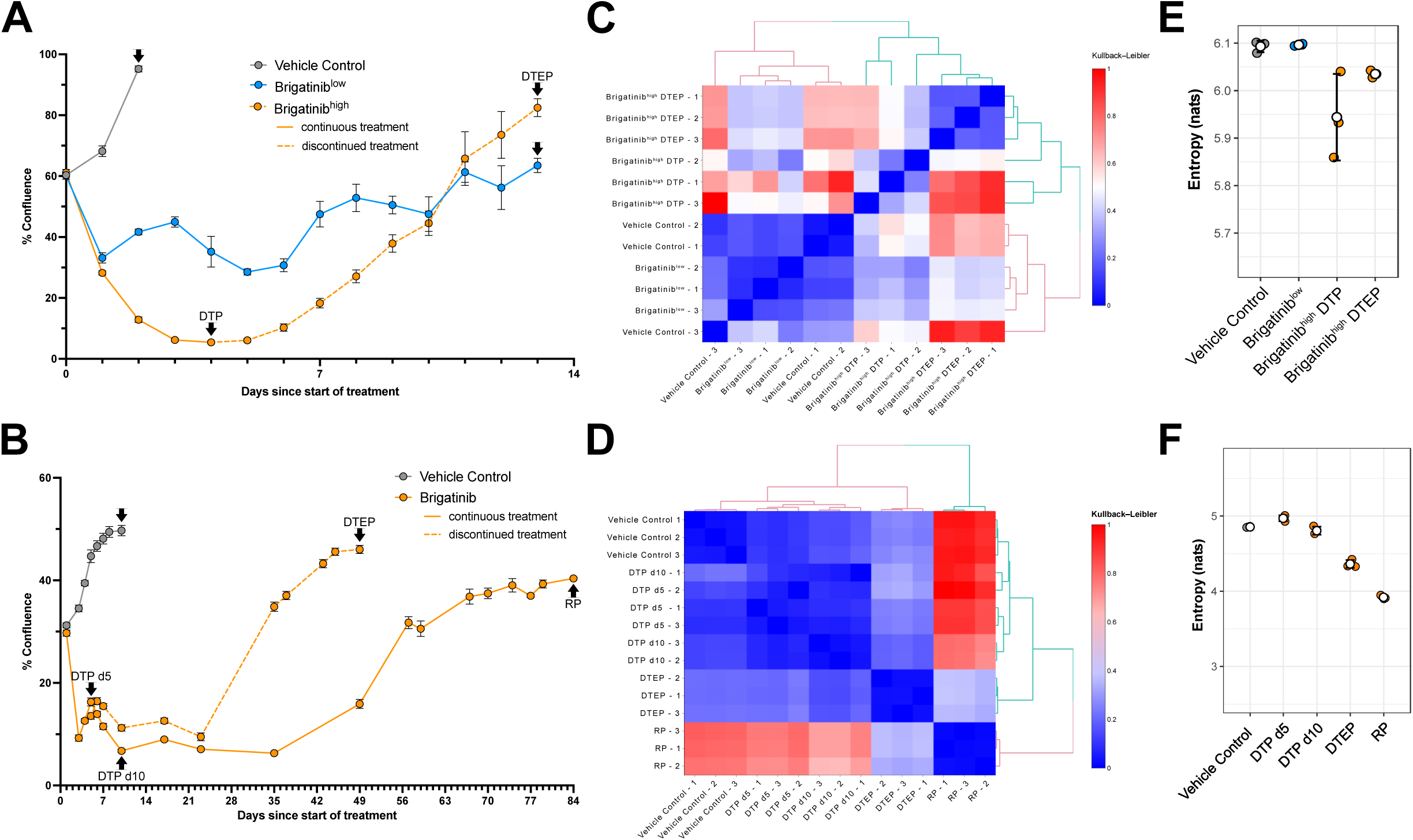
Clonal trajectories in vitro are independent of treatment duration in ALK-positive PF521 and AP59. **A,** Confluency of PF521 BC cells under continuous treatment with vehicle control, 5 µM ceritinib, 1 µM brigatinib, corresponding to the IC₅₀ for confluency reduction (termed Brigatinib^low^) or 2.5 µM brigatinib (Brigatinib^high^). Treatment was withdrawn in the latter on day 4 and cells collected at this time were termed drug-tolerant persisters (DTP). Arrows indicate sampling time points. **B,** Confluency of AP59 BC cells continuously treated with 500 nM brigatinib reduced cell numbers until day 10 (DTPd10), at which timepoint drug-tolerant persisters (DTP) were harvested that than gave rise to a resistant population (RP). Similar to (A), cells were also treated for five days only (DTPd5) and harvested after expansion (DTEP). Arrows indicate sampling time points. **C-D,** Kullback–Leibler divergence across collected PF521 BC **(C)** and AP59 BC **(D)** samples. Color intensity reflects the magnitude of divergence, with blue indicating low divergence (similar barcode distributions) and red indicating high divergence (dissimilar barcode distributions). Hierarchical clustering groups samples with similar barcode abundance profiles. Numbers indicate technical replicates within the same condition. **E-F,** Shannon entropy (MaxRank R = 500) across experimental conditions in **(E)** PF521 BC and **(F)** AP59 BC samples. Individual replicates are shown as circles; open circles indicate group means, and error bars represent standard deviations. Higher entropy indicates greater diversity in barcode abundance. The maximum Shannon entropy at MaxRank R = 500 is approximately 6.21 nats.

### Tumor formation capacity is a major driver of clonal selection *in vivo*

To analyze selection processes in barcoded PF521 and AP59 cells (termed PF521 BC and AP59 BC) *in vivo*, both patient-derived models were injected subcutaneously into the flanks of NSG mice. Fast-cycling PF521 quickly formed tumors, while slow-cycling AP59 cells slowly reached 100 mm^3^ tumor volume **(Figure 3A, B)**. In both patient-derived models, barcode representation already massively shifted between the pre-injection cell pool and tumor samples, indicating that tumor formation was driven predominantly by a small number of highly represented clones **(Figure 3C, D)**. Analyzes of barcode representation revealed lower Shannon entropy in tumors compared to the pre-pool samples for both cell lines **(Figure 3E, F)**. These data indicate that tumor formation capacity is a major bottleneck and a highly selective feature in a patient-derived ALK-positive lung cancer cell population.

**Figure 3.**
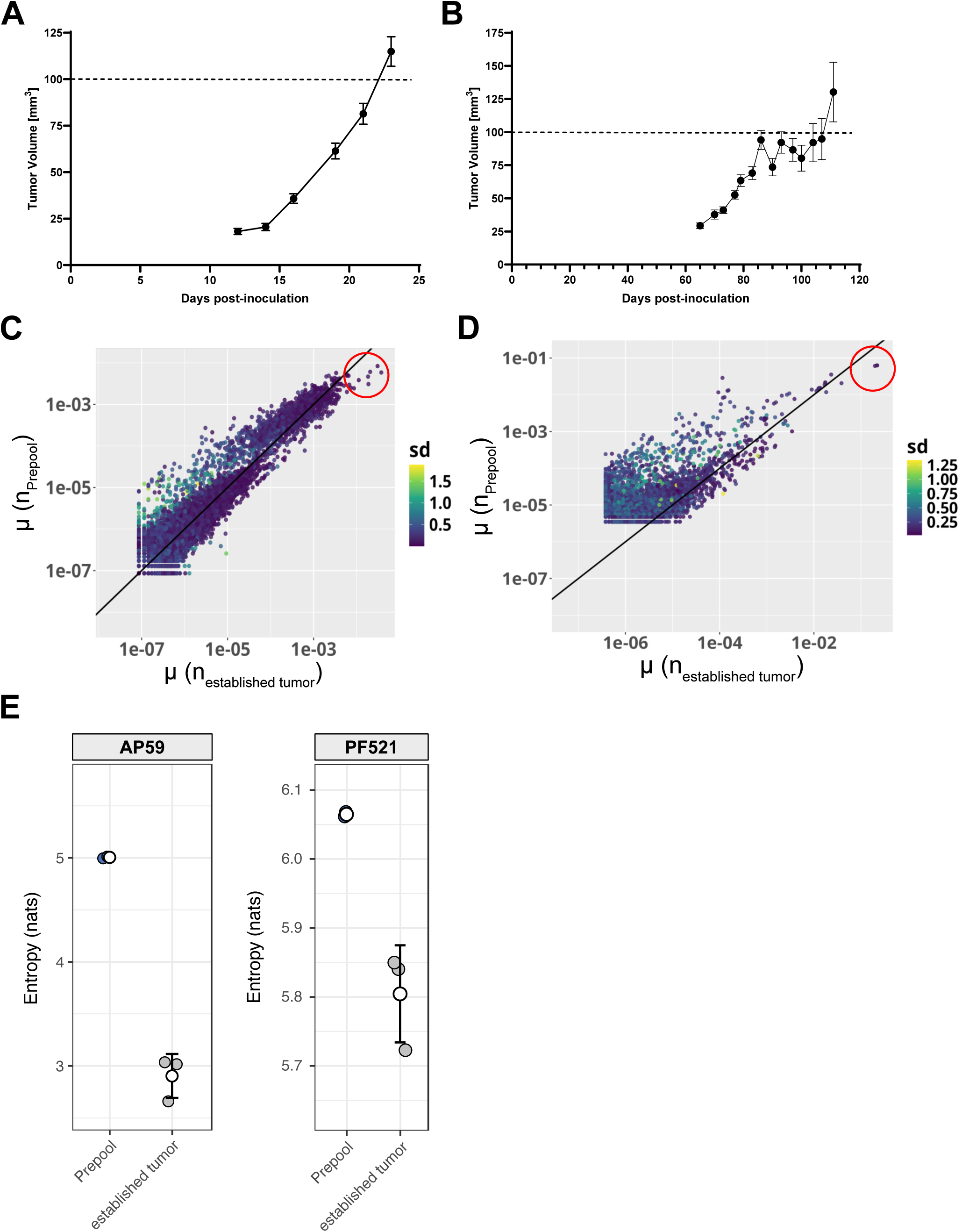
Tumor formation capacity is a major bottleneck in clonal selection of EML4-ALK tumors. **A-B,** Mean tumor volume over time after s.c. injection of 5×10^5^ cells PF521 (A) or AP59 cells (B) in NSG mice, n=5 per group, mean +/-SD. The dashed line indicates tumor volume (100 mm^3^) at harvest that was also time of treatment start in subsequent experiments. **C-D,** Pairwise comparison of barcode frequency showing barcode representation from the pre-injection pool (“prepool”) and of tumors established from PF521 (C) or AP59 cells (D). Red circles indicate highly represented barcodes that are enriched in established tumors compared to the pre-injection pool (“prepool”). **E,** Shannon Entropy was calculated as a surrogate for barcode diversity in the pre-injection pool (“prepool”) and in tumors established from PF521 or AP59 cells.

Next, tumors from PF521BC and AP59BC cells established in NSG mice were allowed to grow until their volume had reached 100 mm^3^ and were then treated with brigatinib to near-complete regression, equivalent to a DTP state.

Interestingly, fast-cycling PF521 immediately responded to treatment, while slow-cycling AP59 cells also slowly responded **(Figure 4A, B)**. Treatment was stopped and tumors allowed to re-grow, equivalent to a drug-tolerant expanding persister state (DTEP, **Figure 4A, B**). Finally, these tumors were re-challenged with brigatinib once DTEP-tumors again reached 100 mm^3^ (reC, **Figure 4A, B**). Of note, treatment with another ALK inhibitor, ceritinib, halted tumor growth in PF521 cells, but had little effect on AP59 cells. For each state, DTP, DTEP and reC, tumor cells were harvested and subjected to barcode sequencing. Analyzes of dynamics within the highly represented barcode population revealed that barcode distribution remained stable across treatment groups and time points and were highly similar to the clonal spectrum at the start of treatment **(Figure 4C)**. Consistent with this finding, Kullback-Leibler divergence analysis revealed no clear hierarchical separation between treatment groups in either model, PF521 or AP59 **(Figure 4D)**. Strikingly, tumor forming capacity was the dominant feature driving further responses of cells to therapy at all time points analyzed. Overall, resistance to ALKi treatment *in vivo* seems to be an inherently present ability co-occurring with tumor forming capacity, both features pointing to selection of more aggressive subclones.

**Figure 4.**
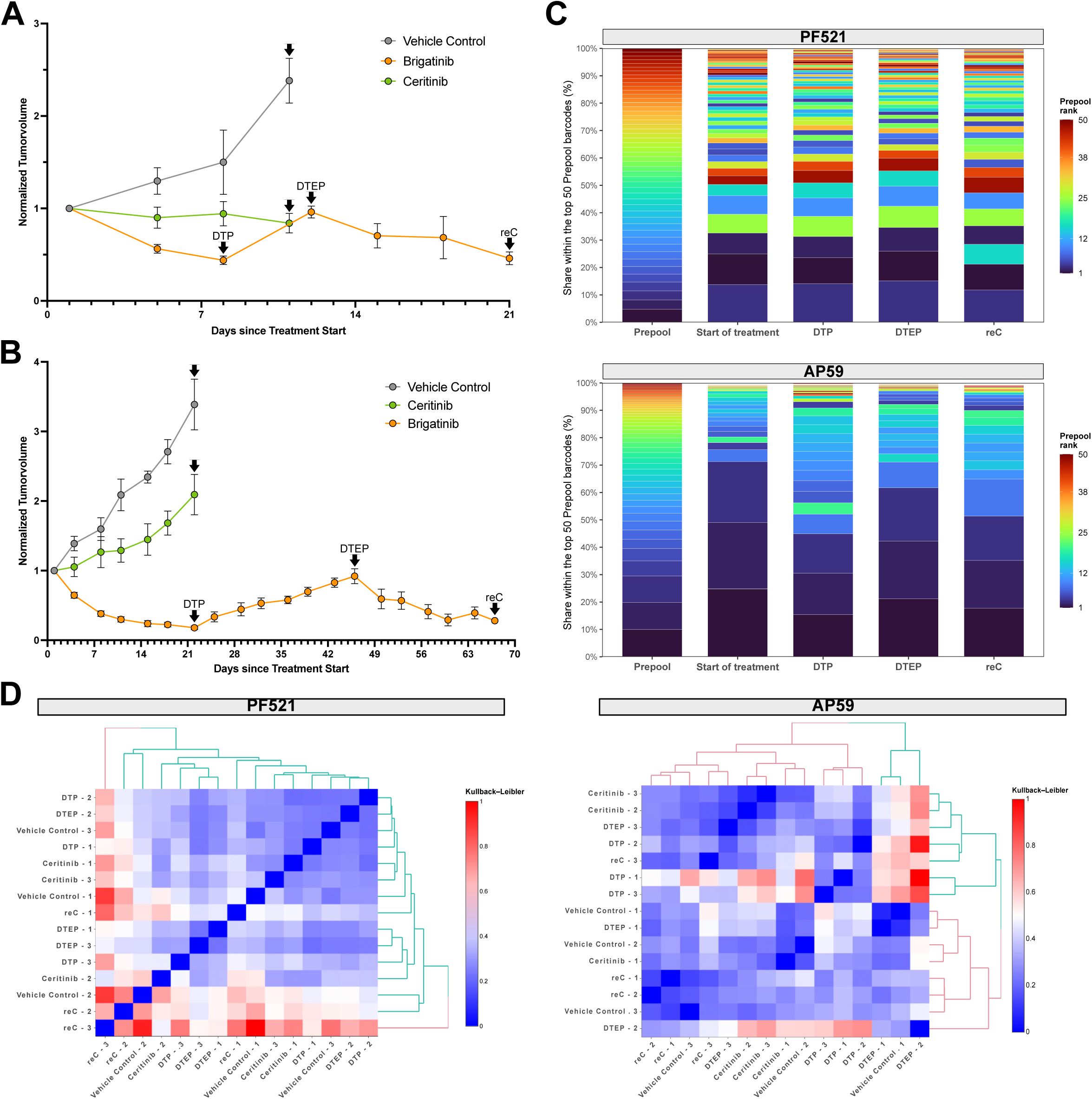
Barcode representation in PF521 and AP59 tumors under ALK-targeting treatment. Subcutaneous tumors were established by s.c. injection of PF521 BC cells (A) or AP59 BC cells (B) into NSG mice and were treated when tumors reached 100 mm^3^ with either vehicle control or ceritinib (25 mg/kg) for three treatment cycles (n=5). **A,** For treatment of PF521 BC tumors, Brigatinib (20 mg/kg) was administered for two treatment cycles, followed by an eight-day drug holiday and two additional treatment cycles. Sampling time points are indicated by arrows. Data are presented as mean ± SEM. **B,** For treatment of AP59 BC tumors, brigatinib (20 mg/kg) was administered for six treatment cycles, followed by a four weeks drug holiday, after which treatment was resumed for six additional treatment cycles. DTP: drug-tolerant persisters analyzed at the end of the first treatment cycle. DTEP: drug-tolerant persisters harvested at the end of the drug holiday. reC: Cells harvested after re-challenge with Brigatinib. **C,** Comparison of scaled mean barcode abundance values for the 50 most abundant barcodes in cells prior to injection (prepool) and in tumors at states indicated (n=3 per condition, top: PF521 tumors, bottom: AP59 tumors). Barcodes are color-coded according to their rank in the prepool samples. **D,** Kullback–Leibler divergence across tumors induced by s.c. injection of PF521 BC (left) and AP59 BC (right) at time points indicated in A and B. Color intensity reflects the magnitude of divergence, with blue indicating low divergence (similar barcode distributions) and red indicating high divergence (dissimilar barcode distributions). Hierarchical clustering groups samples with similar barcode abundance profiles. Numbers indicate technical replicates within the same condition.

### Drug-tolerant populations contain clones with shared phenotypic and genetic characteristics

To analyze the mechanisms underlying ALK-inhibitor treatment response, we performed transcriptomic analysis of PF521 cells treated with brigatinib *in vitro*. RNA sequencing uncovered selective transcriptional upregulation of multiple targets enriched in DTEP cells compared to control PF521 cells **(Figure 5A)**. Functional grouping according to gene ontology terms identified a prominent, highly significant gene cluster located on chromosome 19 and enriched for genes encoding pregnancy-specific glycoproteins **(Figure 5A-B)** belonging to the carcinoembryonic antigen (CEA) family in the DTEP population. Network representation revealed the close correlation of these genes **(Figure 5C)**. To address the question whether these changes were a common feature of DTEP cells, single-cell clones that were significantly enriched following high-dose brigatinib treatment in the DTEP population (C1-C3) and non-enriched clones (C4-C6) were obtained **(Figure 5D)**. All three enriched clones (C1-C3) displayed increased resistance to brigatinib when compared to the parental bulk population **(Figure 6A, Figure S3)**. Also, resistance to anoikis was increased only in C1-C3 cells but not in random clones C4-C6 **(Figure 6B)**. Optical genome mapping revealed that clones C1-C3 shared a copy-number gain of chromosome 19 that spanned most of its long arm (19q), which encodes also several members of the aforementioned CEA gene family cluster **(Figure 6C)**. This finding is in line with upregulation of chromosome 19 genes on mRNA level in the bulk population. Among CEACAM family members, we focused on CEACAM6, which had been identified as upregulated in a single-cell RNA sequencing dataset of aggressive EML4-ALK NSCLC (18). In line with the genomic gains on chromosome 19, clones C1-C3 displayed elevated CEACAM6 mRNA and protein levels, while clones C4-C6 did not display elevated CEACAM6 protein levels **(Figure 6 D-E)**. These findings suggested that treatment enriched clones C1-C3 are in fact brigatinib-resistant and that gain of chr19 including the CEACAM6 locus is a common feature of PF521 DTEP cells.

**Figure 5.**
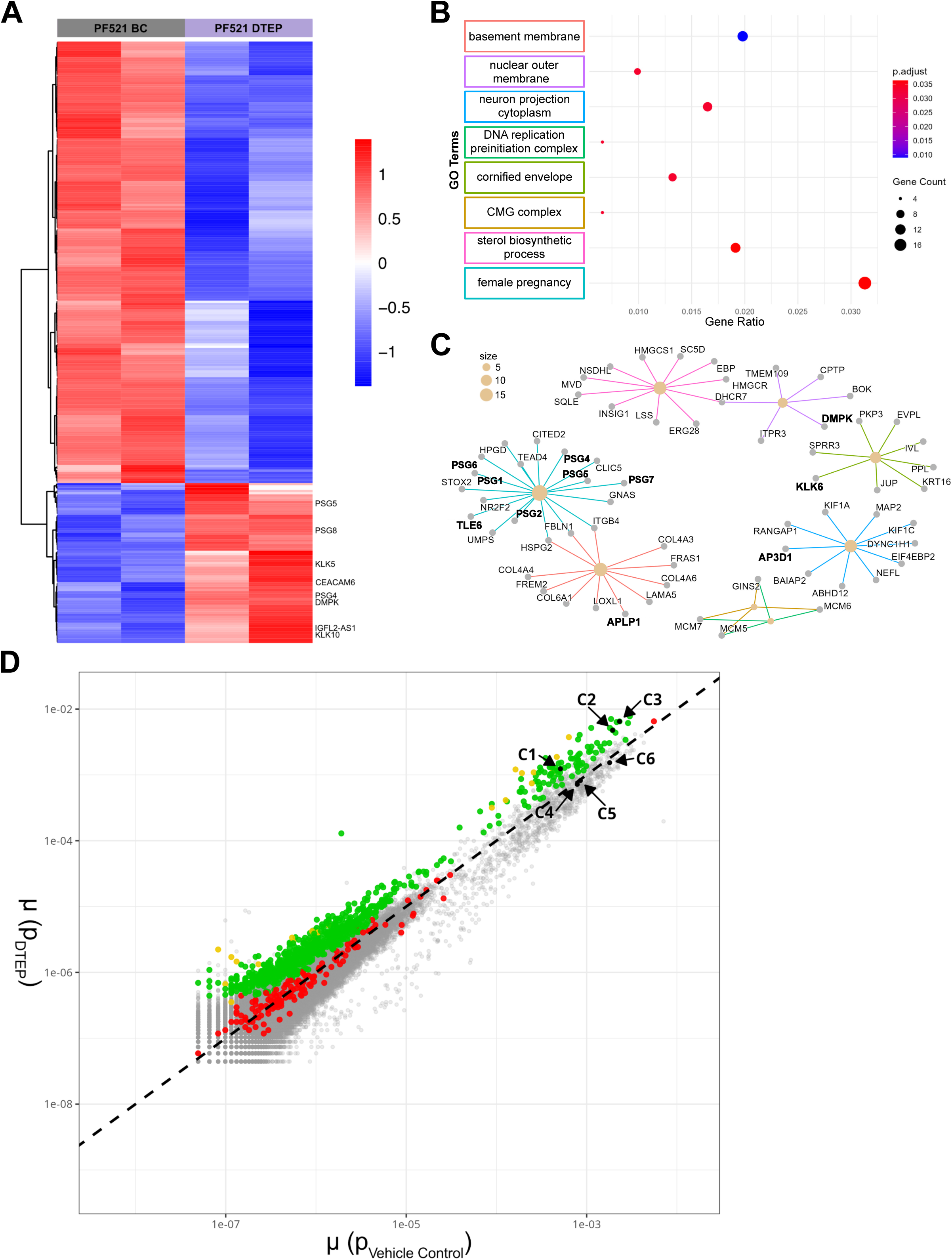
Differences in the transcriptome and the clonal representation upon brigatinib treatment of PF521 cells. **A,** Heatmap of differentially expressed genes (DEGs) between PF521 BC and drug-tolerant expanding persisters (DTEP) thereof after treatment with brigatinib (n = 2 each). Rows represent DEGs, and columns represent individual samples. Hierarchical clustering was applied to the rows. The color scale indicates the direction of relative gene expression changes. Gene names are given for a gene cluster on chromosome 19. **B,** Bubble plot of the top significantly enriched Gene Ontology (GO) Biological Process terms (adjusted p < 0.01) derived from the DEG list in **(A)**. Each bubble represents a GO term; bubble size indicates the number of associated DEGs, and color represents enrichment significance drawn to scale. **C,** Network representation of GO terms taken from **(B)**. Each node represents an individual GO term, with node size proportional to the number of associated differentially expressed genes (DEGs). Connecting line colors correspond to the respective GO term clusters shown in **(B)**. Genes highlighted in bold are located on chromosome 19. **D,** Comparison of barcode representation between drug-tolerant expanding persister (DTEP) populations and control treated cells. Significantly enriched barcodes (green) in DTEPs are marked in green. Barcodes significantly enriched in drug-tolerant persisters (DTP) only are marked in red, and clones that are shared between DTP and DTEP are labeled in yellow. Grey color indicates no significant representation of barcodes between conditions analyzed. Highly abundant clones were selected from the DTEP pool and sequenced. Clones C1-C3 are significantly enriched in the DTEP population and C4-C6 are randomly distributed.

**Figure 6.**
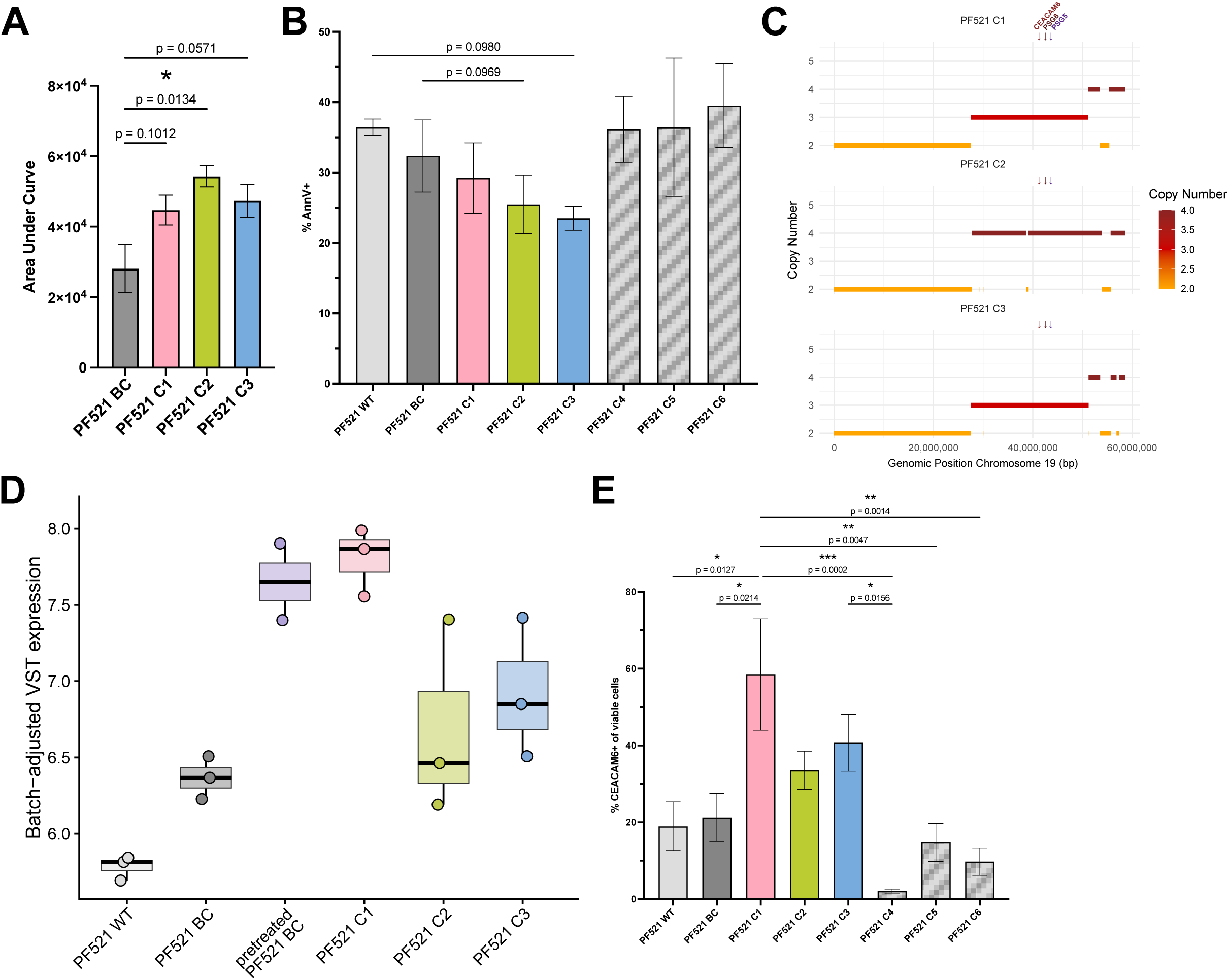
Brigatinib-induced clonal dynamics are associated with increased drug resistance and elevated CEACAM6 expression. **A,** Area under the curve (AUC) metabolic activity was determined after 72 hours of continuous brigatinib treatment for cells indicated (MTT assay, n = 3). **B,** Anoikis survival of PF521 cells and clones derived thereof in non-adherent culture conditions. Annexin V-positive (AnnV⁺) fractions were determined as surrogate marker for induction of apoptosis (n = 3). **C,** Copy-number variation profiles of chromosome 19 in individual single-cell clones PF521 C1–C3 as deduced from optical genome mapping (OGM). Arrows indicate the genomic positions of PSG5, PSG8 and CEACAM6. **D,** Normalized and batch-corrected CEACAM6 transcript abundance across PF521 WT, PF521 BC, brigatinib-pretreated PF521 BC, and PF521 C1–C3 clones. **E,** CEACAM6 surface protein expression, reported as the fraction of CEACAM6-positive cells among viable cells (n = 3). Data are presented as mean ± SEM. Statistical comparisons were performed using one-way ANOVA with Tukey’s multiple-comparisons correction.

### Dissecting the Intrinsic and Extrinsic Functions of CEACAM6 in ALK-TKI Resistance

CEACAM6 has been associated with aggressive tumor properties via cell-autonomous mechanisms or extrinsic interactions with the tumor microenvironment (19–22). Accordingly, we sought to explore a possible link between CEACAM6 expression, T cell interaction and ALK-TKI resistance. To this end, stable overexpression of CEACAM6 in PF521 WT cells was achieved **(Figure 7A)**. Additionally, CEACAM6 expression was silenced by shRNA in CEACAM6^high^ clones C1-C3 **(Figure 7B)**. As CEACAM6 has been shown to interfere with CEACAM1 on T cells to abrogate T cell functions (22), CEACAM6^high^ clones C3 and its CEACAM6-knockdown derivative were incubated with antigen-specific CD8^+^ T cells. Killing of tumor cells associated with CEACAM6 expression as a higher fraction of PF521 C3 cells survived T cell-mediated killing compared to C3 cells, in which CEACAM6 was silenced by shRNA **(Figure S4 A-B)**. These data indicate that CEACAM6 may contribute to immunotolerance by dampening T cell responses. Focusing on cell-autonomous mechanisms of resistance, overexpression of CEACAM6 in parental PF521 cells induced a significantly increased resistance to brigatinib, whereas shRNA-mediated knockdown of CEACAM6 in the treatment enriched CEACAM6^high^ clones C1-C3 did not affect drug resistance **(Figure 7 C-D, Supplemental Figure 5 A-D)**. This asymmetric behavior indicates that CEACAM6 expression may contribute to ALK-TKI resistance, but that clones C1-C3 acquired additional mechanism of resistance to brigatinib that remain to be identified. Mechanistically, CEACAM6 overexpression is known to activate SRC/FAK signaling and to suppress anoikis by homophilic interactions in lung adenocarcinoma models, and high CEACAM6 expression correlates with poor clinical outcomes especially in particularly in patients with lung adenocarcinomas (20). In line with this, combined treatment with brigatinib and SRC-family inhibitor dasatinib acted in a highly synergistic manner across all tested clones and control cell lines **(Figure 7E)**. However, this effect did not correlate with CEACAM6 expression levels suggesting that targets other than SRC likely contribute to the synergistic effect of combining brigatinib and dasatinib. Together, these data show that CEACAM6 expression is sufficient but not necessary to explain cell-autonomous resistance to brigatinib. Importantly, re-analyzes of single-cell RNA seq data from NSCLC (23) confirmed upregulation of CEACAM6-RNA specifically in ALK-positive NSCLC progressing upon TKI treatment, but not in therapy-naïve samples **(Figure 7F)**. This is neither observed in relapsing BRAF- nor EGFR-mutant tumors, which do not present with elevated CEACAM6 expression in progressing disease compared to untreated samples **(Figure S6)**. This notion strongly supports our findings that CEACAM6 is a bona fide novel marker for TKI-resistant ALK-positive NSCLC.

**Figure 7.**
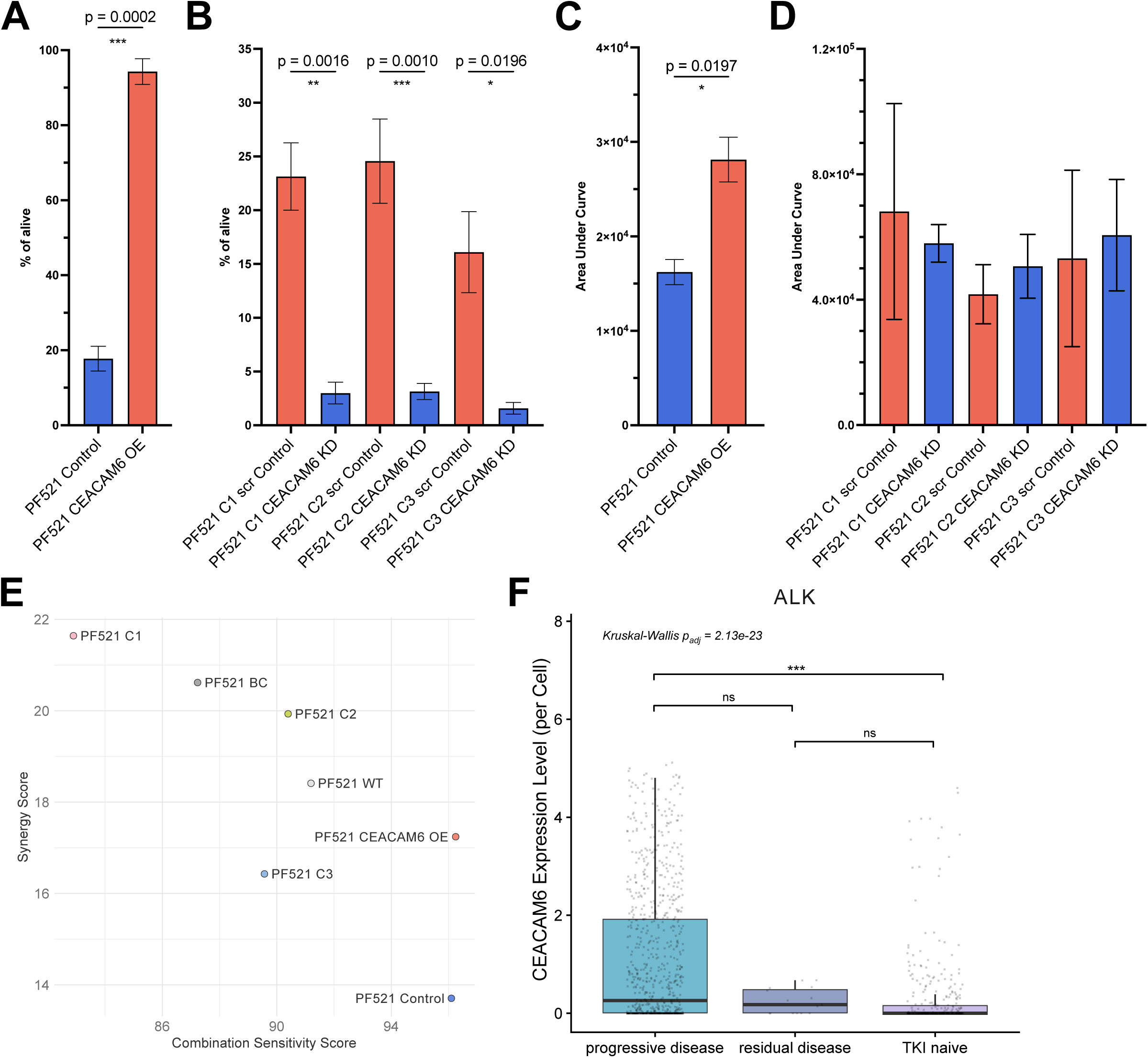
Resistance to brigatinib treatment depending on CEACAM6 expression in PF521 cells. **A-B** Cell-surface CEACAM6 expression in **(A)** CEACAM6-overexpressing (OE) PF521 WT cells (% CEACAM6+ of viable cells; n=4 each) and in **(B)** CEACAM6 knockdown (KD) cells derived from CEACAM6^high^ PF521 clones C1-C3 (n=3 each). Data are presented as the fraction of CEACAM6^+^ cells of viable cells. **C-D,** Area under the curve (AUC) metabolic activity quantifying Brigatinib sensitivity in **(C)** CEACAM6 OE and corresponding control cells or **(D)** PF521 CEACAM6 KD derived from CEACAM6^high^ PF521 clones C1-C3. (MTT assay, data are presented as mean ± SEM). Statistical comparisons were performed using one-way ANOVA with Tukey correction. **E,** Combination sensitivity score map summarizing Bliss synergy scores for combining dasatinib and brigatinib in cell lines indicated. Synergy scores >10 indicate true synergism. **F,** CEACAM6 expression in progressing EML4-ALK tumors compared to the residual disease state and TKI naïve patients. Re-analyzes of single-cell RNA expression data reported in (23).

## Discussion

Single-cell barcoding allows for tracing individual cell fates, which can be exploited to determine clonality of responses to therapy in heterogeneous cancer cell populations. We here describe the CORE platform, which enables introducing 4^9^ different barcodes labels for marking >260,000 cells individually, thus allowing single cell analysis for clonal evolution. Optimization of transduction efficiency and expansion of the vector pool into multiple replicates was conducted to facilitate tumor cell labeling and identification of clonal representation in tumors under attack by therapy using EML4-ALK lung cancer (NSCLC) as a model system. EML4-ALK rearrangements define a clinically distinct subgroup of NSCLC occurring predominantly in younger, never- or light-smoking patients with adenocarcinoma histology. While these tumors have a high propensity to form brain metastases (3,24,25), they are characterized by marked sensitivity to ALK tyrosine kinase inhibitors that have tremendously improved long-term patient survival. Still, development of resistance is limiting cure from the disease, which continues to be extremely difficult to achieve. On-target resistance in the ALK gene has been extensively characterized and mutations in the ALK kinase domain are now, at least in principle, almost always druggable. One major challenge in relapsing disease is the development of off-target resistance, which affects half of all patients treated with ALK inhibitors and that is still poorly characterized (26). We here used two clinically relevant models derived from EML4-ALK rearranged NSCLC to resolve the mechanisms contributing to ALK inhibition on single cell level using CORE barcoding. In fast-cycling, treatment-naive PF521 cells (16) we found a correlation between clonal selection *in vitro* only at high drug concentrations, but not after sublethal doses (IC_50_) of brigatinib, a second-generation ALK inhibitor. Interestingly, PF521 cells were unable to survive continuous high-dose treatment with brigatinib, while slow-cycling AP59 cells, which were newly derived from malignant pleural effusion of an ALKi-experienced patient, presented outgrowth of a resistant cell population after continuous treatment with brigatinib. This is consistent with the concept of “drug dependence”, according to which sub-therapeutic drug concentrations fail to select resistant subpopulations from a sensitive background (27). These data are also in line with therapy-induced selection of pre-existing resistant subsets of the total cell population rather than a stochastic *de novo* acquisition of resistance. This interpretation is further supported by the observation that a drug efficacy threshold is required to select inherently resistant clones, whereas lower drug pressure allows a broader window for adaptive processes. This effect has also been described in other cancer cells upon treatment discontinuation (28). These findings underscore the role of intratumoral heterogeneity and clonal selection as key drivers of resistance in a controlled setting.

In addition, *in vivo* experiments in immunocompromised mice revealed a distinct pattern: while drug-induced selection played a role in shaping clonal dynamics, the tumor-initiating capacity of specific clones—rather than intrinsic drug resistance—proved to be the dominant factor determining the clonal composition of established tumors. This aligns with findings in other cancer models, where xenograft formation strongly favors oligo- or monoclonal outgrowth (29–31). Crucially, tumor initiation in vivo is governed by cellular states established *prior* to drug exposure, meaning the clonal outcome is dictated by the pre-existing functional hierarchy—not by the drug response itself (32). This suggests that, in the complex tumor microenvironment of the engrafted host, factors such as tumor-initiating capacity, proliferative fitness, and interactions with stromal cells may override intrinsic drug sensitivity in determining long-term clonal dominance. Notably, the clones that emerge as dominant post-transplantation often exhibit both high tumor-initiating potential and intrinsic drug resistance, indicating that these traits frequently co-occur within the same clonal populations, underscoring their aggressiveness.

A key discovery of our study was the identification of treatment-enriched clones harboring copy-number gains encompassing the CEACAM6 locus, representing a possible novel off-target resistance mechanism against ALK-TKI. CEACAM6^high^ clones exhibited significantly increased resistance to the ALK inhibitor brigatinib *in vitro*. Notably, while modulation of CEACAM6 expression altered resistance levels, it did not fully reverse the phenotype, indicating that CEACAM6 is sufficient but not necessary for ALK-TKI resistance. CEACAM6 has been reported to associate with aggressive tumor behavior in different tumor types (33–35). CEACAM6 can act in a cell autonomous manner via SRC kinase signaling as well as by heterotypic interaction of tumors and T cells to invigorate tumor cell survival and dampening of tumor-immune responses, respectively (20,22,36). A recent report demonstrated that CEACAM6 expression is high in lung adenocarcinoma compared to squamous lung cancer (37). In murine models of ALK-dependent lung cancer pharmacological interference with pathways downstream of CEACAM6, including SRC inhibition by the multikinase inhibitor dasatinib had been suggested (38). PF521 cells and CEACAM6^high^ clones were highly sensitivity to dasatinib monotherapy, which hampered the analyzes of synergy between Dasatinib and ALK-TKIs in our model systems. Beyond cell-intrinsic resistance, CEACAM6 expression has been linked with resistance to PD-1 directed immunotherapies by interaction with CEACAM1 on T cells to dampen T cell activation (22). Comparing isogenic cell pairs with different CEACAM6 expression levels, we also found CEACAM6^high^ expression linked to increased resistance to T cell-mediated killing *in vitro*. This suggests that CEACAM6 may contribute to immune escape by shielding resistant clones from immune surveillance. This dual function in both intrinsic drug tolerance and immune escape positions CEACAM6 as an attractive candidate for combination strategies. Several approaches including CEACAM6-directed antibodies or antibody-drug conjugates have already entered clinical evaluation in CEACAM6-expressing solid tumors (39–41), however, it remains to be determined whether CEACAM6-targeting would be generally efficient in EML4-ALK rearranged lung tumors.

In conclusion, this study provides mechanistic insight into the clonal evolution of EML4-ALK-positive NSCLC under ALK-targeted therapy. These results contribute to the notion that resistance to targeted therapy is a multifaceted process shaped by intrinsic genetic adaptation that can also affect the microenvironment and tumor-immune interactions. Single-cell barcoding has the power to uncover the interplay between selection pressure, clonal fitness, and tumor-initiating potential, thus helping to uncover off-target resistance in EML4-ALK driven lung cancer. This work reinforces the view that personalized, adaptive treatment approaches must account for tumor heterogeneity and evolutionary dynamics to overcome resistance and to achieve durable remissions in EML4-ALK driven lung cancer.

---

**Supplemental Figure 1-.**
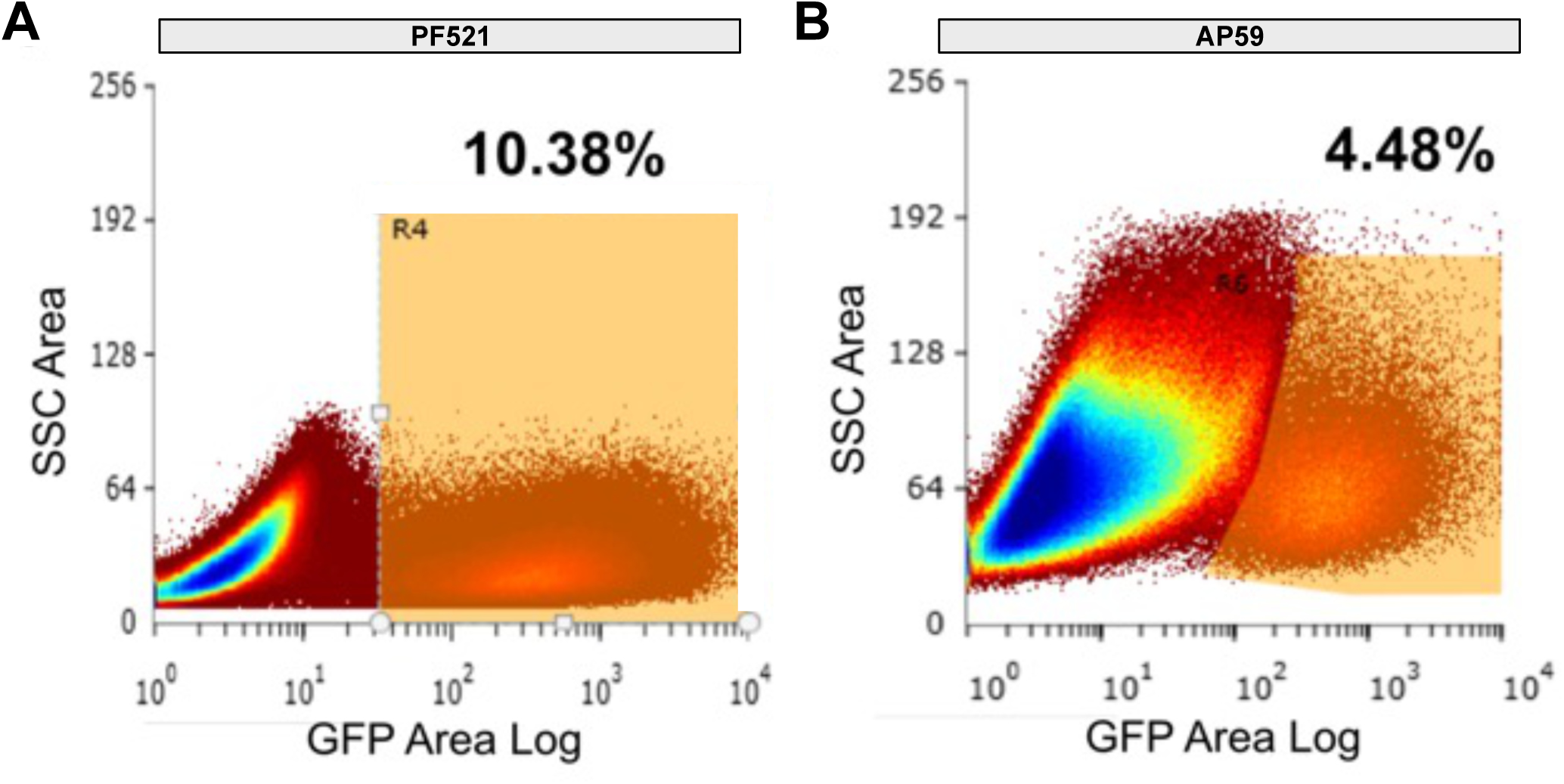
Sorting of barcoded cells based on GFP expression. Expanded cells following transduction with the CORE barcode library (using 1 × 10⁶ cells) were sorted based on GFP expression by fluorescence-activated cell sorting (FACS). **(A)** In PF521 (A) and AP59 cells (B) transduced with the barcode vector, 10.4% of cells and 4.5% of cells were GFP-positive, respectively. The GFP-positive fractions were collected by cell sorting and expanded to establish the barcoded cell populations termed PF521 BC and AP59 BC, respectively.

**Supplemental Figure 2-.**
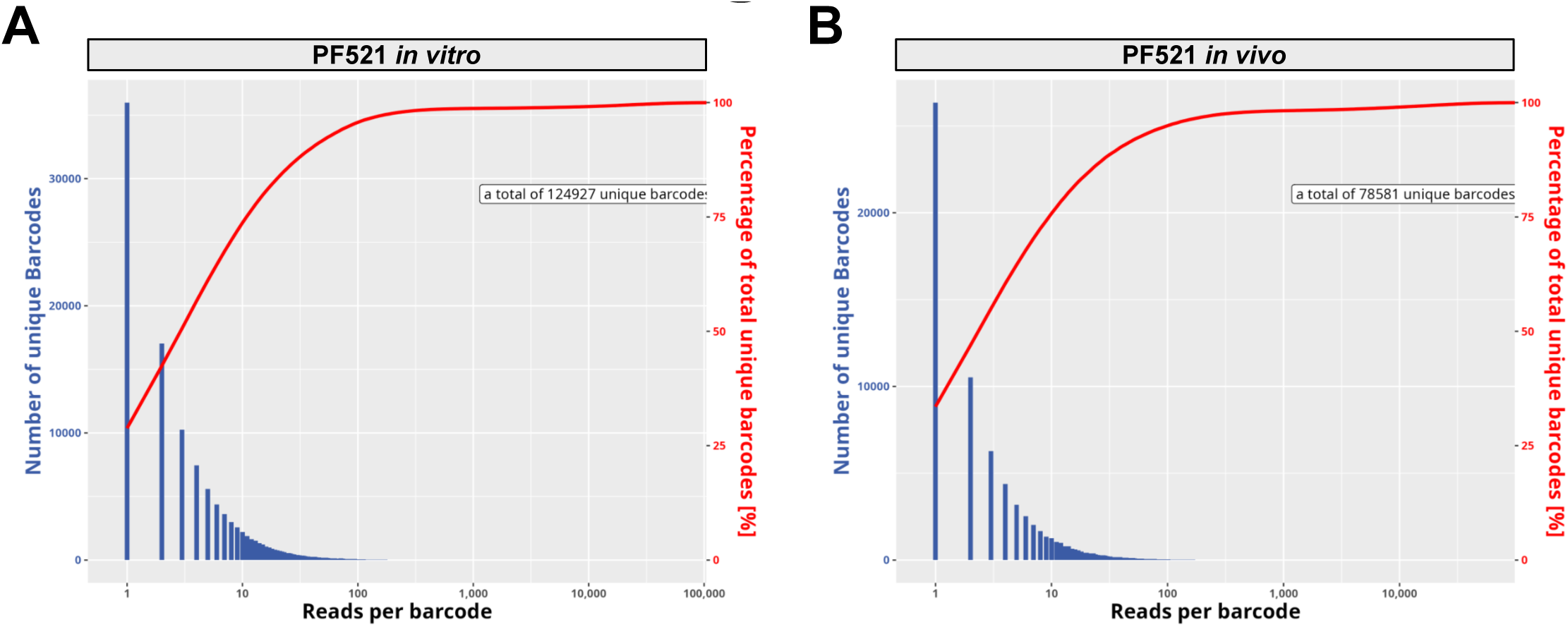
Single-cell barcoding complexity and distribution in patient-derived ALK-positive NSCLC models in vitro and in vivo. Merged distributions of unique CORE barcodes from the experimental prepool samples of (A) PF521 *in vitro* and (B) PF521 *in vivo* experiments. Library complexity for each dataset was assessed by NGS. Read distributions per barcode are shown in blue, and the cumulative barcode distribution of the plasmid pool library is shown in red.

**Supplemental Figure 3-.**
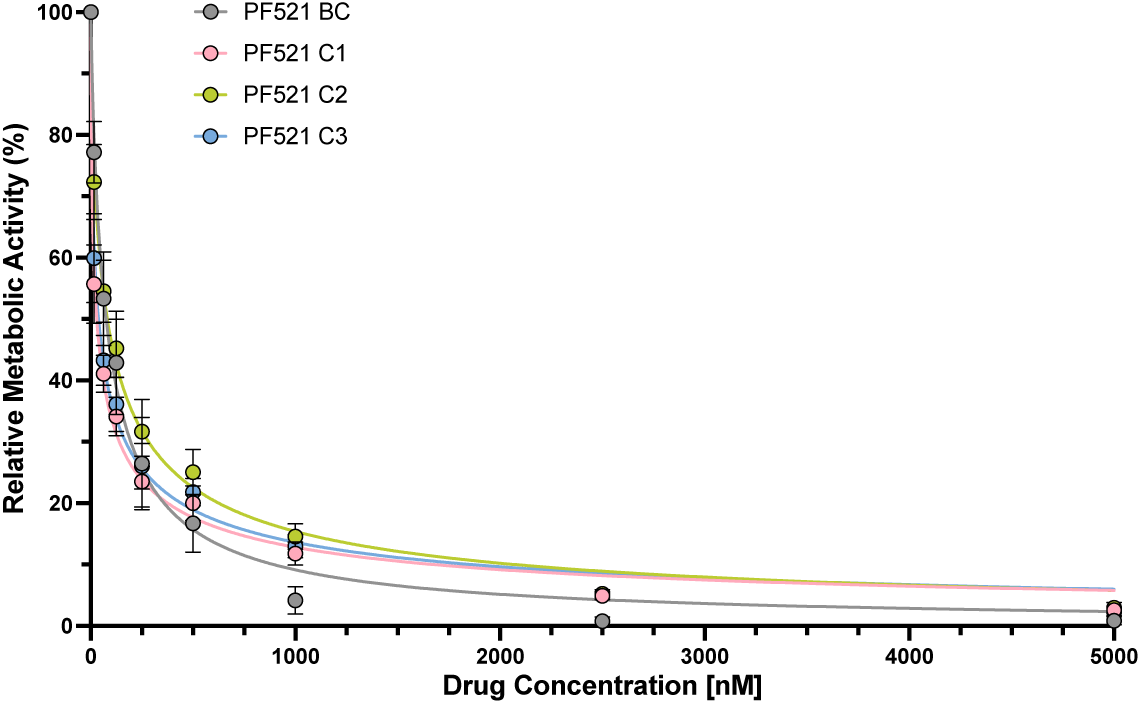
Metabolic activity in DTEP cells upon treatment with brigatinib. Normalized metabolic activity following 72 hours of continuous brigatinib treatment, assessed using an MTT assay in PF521 clones enriched in the DTEP population (C1–C3) compared to barcoded PF521 cells (PF521 BC, n= 3 each).

**Supplemental Figure 4-.**
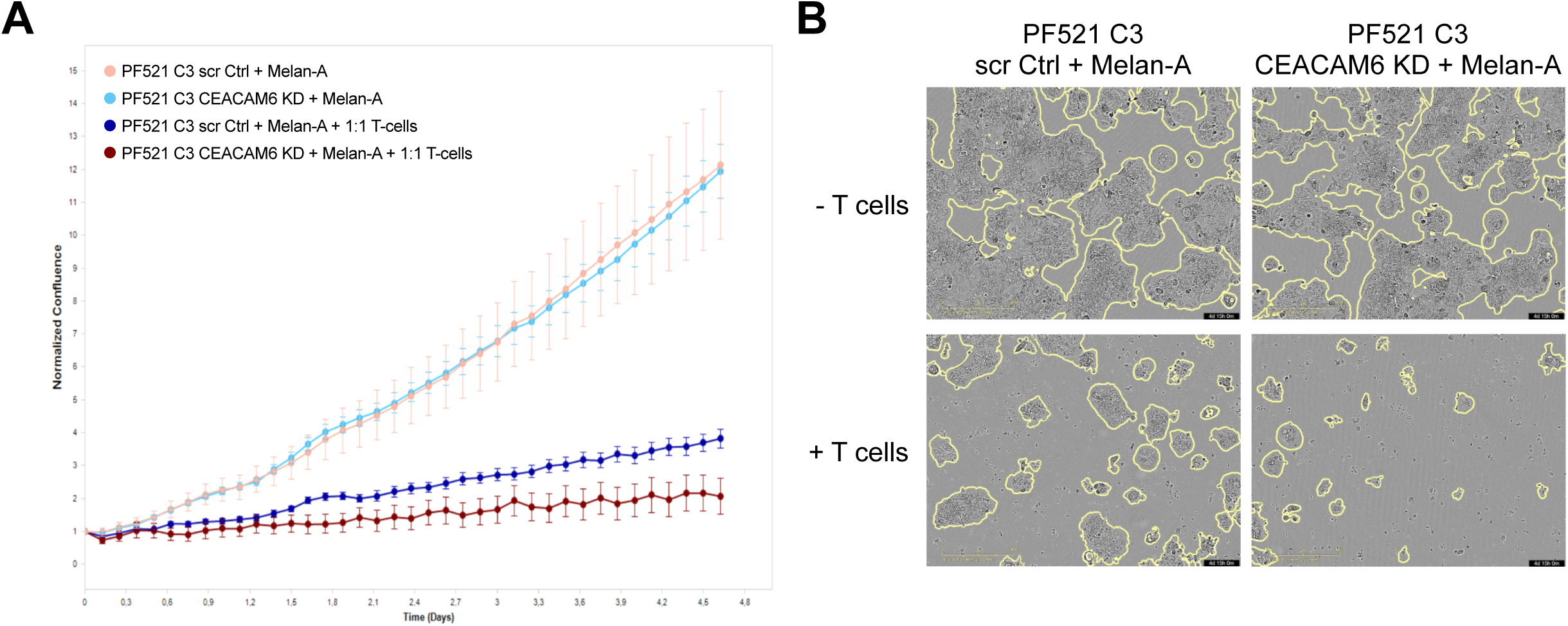
T cell-mediated killing of PF521 cells with different CEACAM6 expression levels. Quantification of T cell-mediated killing efficiency in PF521 C3 cells with high CEACAM6 expression (scr Ctrl) and subclones thereof with shRNA-mediated CEACAM6 down-regulation (C3 CEACAM6 KD). **A,** Ctrl cells or CEACAM6 KD cells were incubated with a MelanA-specific peptide and then exposed to MelanA-specific T cells and continuously monitored for 108 hours. **B,** Representative images of cell culture wells with or without T cell addition.

**Supplemental Figure 5-.**
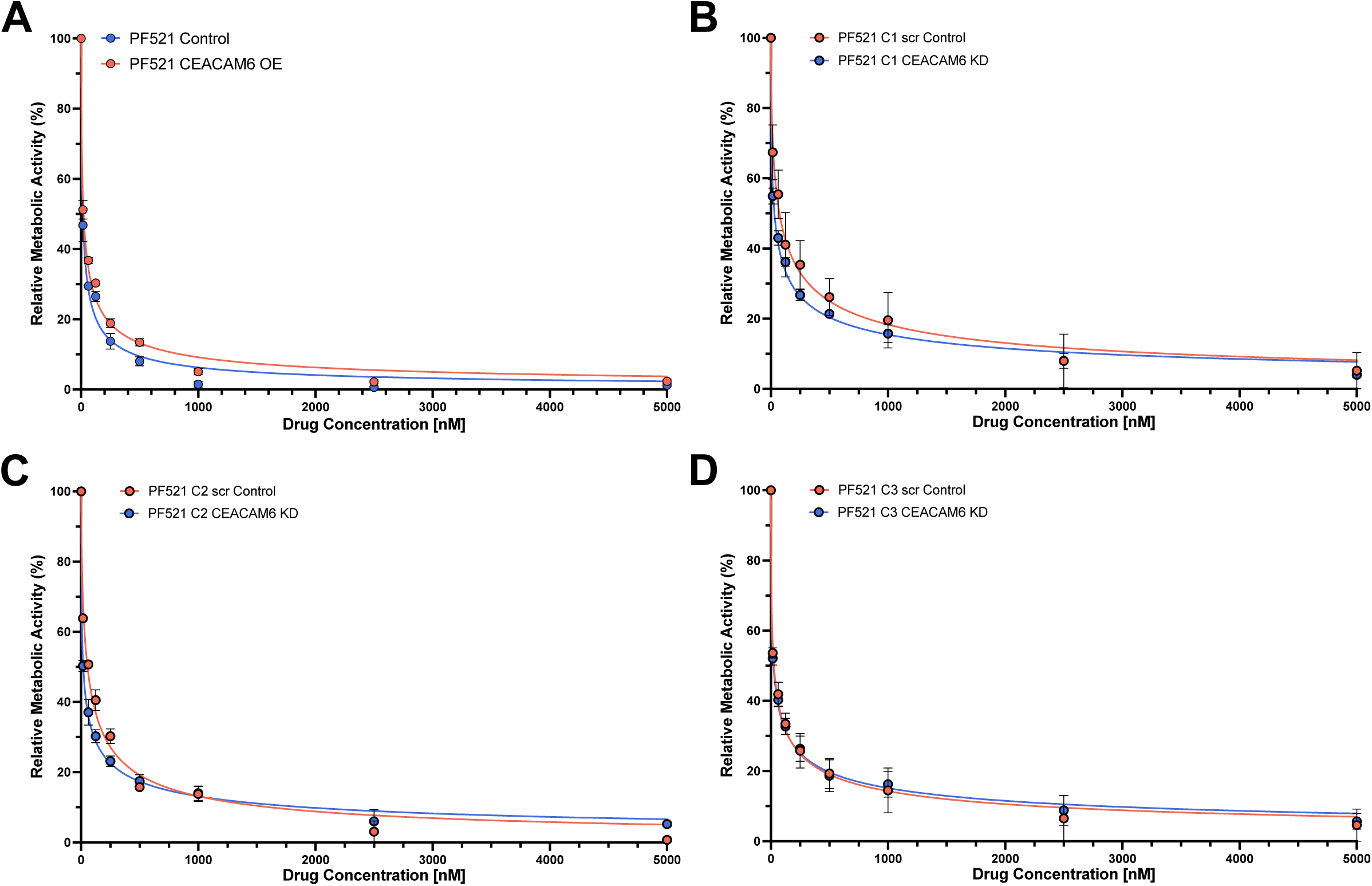
Metabolic activity of PF521 cells with different CEACAM6 expression levels upon treatment with brigatinib. Normalized metabolic activity following 72 hours of continuous brigatinib treatment. **A,** Comparison of PF521 control cells and PF521 cells transfected with a CEACAM6-encoding vector and thus overexpressing CEACAM6 (CEACAM6 OE). **B-D,** Comparison of PF521 clones C1-C3 that carry a genomic gain in CEACAM6 and that were either control-transfected (Scr) or transfected with an shRNA directed against CEACAM6 (CEACAM6 KD). (MTT assay, n= 3 each).

**Supplemental Figure 6-.**
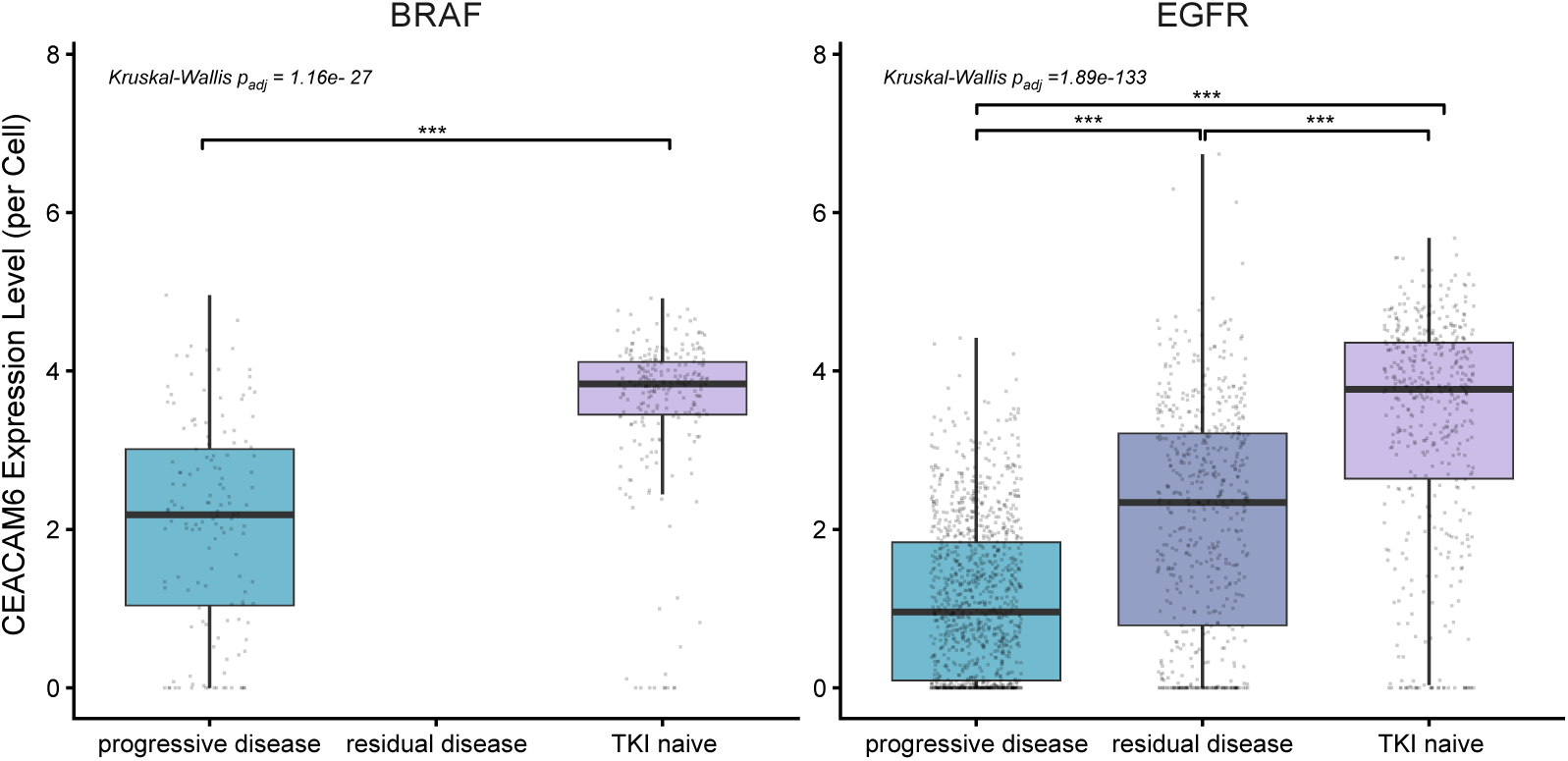
CEACAM6 expression in NSCLC with oncogenic driver mutations. CEACAM6 expression was compared in BRAF-(left) or EGFR-(right)mutant NSCLC at stages indicated (progressive disease, residual disease or TKI-naïve). Re-analyzes of single-cell RNA expression data reported in (23).

## Notes

### Competing Interest Statement

Alexander Schramm: travel support from Roche. Institutional research funding to University Hospital Essen from Bristol-Myers Squibb, Amgen, Roche.
Martin Schuler: institutional grants from Astra Zeneca, Bristol Myers Squibb and Johnson and Johnson. Personal fees from Amgen, AstraZeneca, Blueprint Medicines, Bristol Myers Squibb, Gilead, GlaxoSmithKline, Immunocore, Johnson and Johnson, MSD, Novartis, Regeneron, Roche, and Sanofi
Marcel Wiesweg: consultancy fees and advisory Role: Amgen, AstraZeneca, BeOne Medicines, Bristol-Myers Squibb, Daiichi Sankyo, Eisai, Janssen, Lilly, MSD, neoConnect GmbH, Novartis, Pfizer, Roche, Takeda. Travel support from Amgen, Janssen, Daiichi Sankyo, Roche. Institutional research funding to University Hospital Essen from Amgen, Takeda. All grants were outside the submitted work.
All other authors declare no competing interests.

### Funding

- Wilhelm Sander Stiftung: 2020.166.2

